# Coevolution of Eukaryotic SNARE Stoichiometry and Terminal Charge Gates Lipid Entry Across Organellar and Exocytic Fusion Pores

**DOI:** 10.64898/2026.12.23.776553

**Authors:** Sang Su Woo

**Author notes:** **Author contributions:** S.S.W. designed research, performed evolutionary and molecular dynamics analyses, and wrote the paper. **Competing interests:** S.S.W. is the founder and CEO of SALM Corp. The author declares no competing financial interest related to this work.

## Abstract

Models of SNARE-mediated membrane fusion derive primarily from neuronal exocytosis (STX1A–SNAP25–VAMP2), a two-transmembrane-domain (2-TMD; 1v:1t) complex lacking Qbc TMDs. By contrast, most intracellular fusion pathways—including endosome-to-*trans*-Golgi (TGN) transport (STX16–VTI1A–STX6–VAMP4)—employ four tail-anchored SNAREs (4-TMD; 1v:3t), crowding 15 target-membrane helices into a five-complex junction. How this threefold target crowding reshapes pore hydration and lipid entry remains unresolved. Across 3,285 non-redundant SNAREs from 229 species, we identify a macroevolutionary transition orthogonal to monomeric thickness sorting: plasma-membrane 2-TMD fusogens coupled Qbc TMD loss and palmitoylation with cytosolic juxtamembrane (JMD) hyper-basicity and juxta-luminal C-terminal Lys/Arg pruning (OR = 11.09, *P* = 4.19 × 10^−28^; species-paired *P* = 1.16 × 10^−18^ across 160 species). Explicit-membrane CHARMM36m all-atom simulations show that pre-assembled 2-TMD (STX1A, STX4) and 4-TMD (STX16/VTI1A/STX6) target barrels undergo central hydrophobic dewetting at equilibrium (0 midplane waters), arguing against pure proteinaceous conduction while verifying persistent luminal-leaflet Lys/Arg–phosphate salt-bridge ratchets (3.4 ± 1.4 per ring) in 4-TMD collars. In dual-bilayer Martini 3 *trans*-SNARE simulations (*n* = 3 independent replicates), neuronal 2-TMD rings symmetrically recruit 21.3 ± 3.8 cytosolic phosphatidylserine (POPS) molecules, reaching a 15.41 ± 0.34 Å vertical phosphate cleft. Conversely, 4-TMD concentric collars block target-leaflet POPS entry (0.44 ± 0.75 vs. 10.90 ± 1.79; *P* = 0.0040) and arrest bilayers at an 18.53 ± 1.43 Å hydrated gap that is not relieved by juxta-luminal Lys/Arg mutation (21.12 ± 1.88 Å; *P* = 0.13 vs. WT, *P* = 0.031 vs. 2-TMD). Ancestral 4-TMD stoichiometry and juxta-luminal Lys/Arg ratchets thus establish sequential steric and electrostatic checkpoints against unregulated organelle fusion.

**SIGNIFICANCE STATEMENT:** Biological membrane fusion is commonly modeled after synaptic exocytosis, where streamlined SNARE complexes place only one transmembrane helix in each membrane to nucleate a lipid-lined pore within sub-milliseconds. Yet most intracellular trafficking pathways retain four transmembrane helices per complex, crowding three helices per complex into the target membrane. Integrating pan-eukaryotic comparative genomics across 229 species with coarse-grained and all-atom molecular dynamics, we show that neither topology forms a water-conducting pure protein channel. Instead, four-transmembrane SNARE rings operate as self-braking collars: outer target-membrane helices and conserved luminal basic staples block bulk anionic-lipid entry and hold bilayers at a hydrated docking gap, whereas exocytic SNAREs pruned these barriers to accelerate lipid-assisted pore nucleation.

## Introduction

Eukaryotic membrane fusion along the secretory and endolysosomal pathways is driven by the directional zippering of *trans*-SNARE complexes into four-helix coiled-coil bundles (Qa, Qb, Qc, and R) [1, 2]. For two decades, biophysical debate over the nascent 1–2 nm fusion pore centered on whether SNARE transmembrane domains (TMDs) assemble into a gap-junction-like proteinaceous channel, as proposed from conductance mutagenesis of neuronal Syntaxin-1A (STX1A) [3], or perturb opposing lipid leaflets to open a proteolipidic pore [3–6]. Converging evidence from nanodisc electrophysiology, coarse-grained (CG) trajectories, and microsecond all-atom molecular dynamics (MD) has largely settled this question for synaptic secretion: in the neuronal STX1A–SNAP25–VAMP2 system, the conducting pore is a proteolipidic hybrid lined by tilted JMD/TMD residues and anionic phospholipids, which subsequently dilates via entropic SNARE crowding [4–7]. However, synaptic exocytosis represents a topologically streamlined specialization rather than the ancestral eukaryotic rule. Because SNAP25 and its non-neuronal paralog SNAP23 lack TMDs and attach peripherally via palmitoylated cysteines, exocytic SNAREpins insert only one helix into the vesicle membrane and one into the plasma membrane (1v:1t, 2-TMD stoichiometry) [7]. By contrast, prototypic Asgard archaeal SNAREs assemble as tail-anchored homotetramers [11], and the majority of intracellular eukaryotic trafficking pathways —including ER-to-Golgi transport, endosomal fusion, and retrograde endosome-to-TGN transport (STX16–VTI1A–STX6–VAMP4)—retain four separate tail-anchored subunits, concentrating three target-membrane helices against one vesicular R-SNARE helix per complex (1v:3t, 4-TMD stoichiometry) [8–11].

This 1v:3t asymmetry introduces a severe geometric packing constraint whenever multiple SNAREpins cooperate at a fusion site. Single-pore and liposome reconstitution studies indicate that sustained pore opening typically recruits three to seven SNARE complexes [5, 6]. At a five-complex 4-TMD junction, the vesicle membrane accommodates five R-SNARE helices, whereas the opposing target membrane must pack fifteen TMDs (five copies each of Qa, Qb, and Qc) around the fusion neck. Placing fifteen alpha-helices (~10–11 Å van der Waals diameter each) into a single contiguous ring forces an initial lumen exceeding 4 nm in diameter that traps a bilayer plug, whereas packing them concentrically interposes ten outer Qb/Qc helices directly between the inner Qa core and surrounding membrane lipids. Although a recent pan-eukaryotic survey demonstrated that monomeric SNARE TMD amino acid composition (Phe versus Ile enrichment) reflects organelle membrane thickness for protein sorting under the assumption that all SNAREs share an identical fusogenic mechanism [20], monomeric sorting metrics do not distinguish late endosomal/TGN 4-TMD SNAREs from plasma-membrane 2-TMD SNAREs, nor do they address many-body crowding at multi-SNARE fusion junctions.

Comparative inspection of canonical terminal sequences further suggests that TMD stoichiometry co-evolved with opposing charge architectures on the cytosolic and luminal faces of the membrane. Plasma-membrane exocytic Qa- and R-SNAREs (STX1A, STX4, VAMP2, VAMP8) combine dense polybasic clusters (+5 to +6) in their cytosolic JMDs with uncharged or dipolar luminal/extracellular C-termini (…GGIFA, …VTVVG, …VYFST), consistent with experimental findings that appending even one or two basic residues (Lys) to the luminal C-terminus of neuronal VAMP2 severely inhibits exocytic fusion [22]. Paradoxically, canonical human TGN 4-TMD SNAREs conserve basic triads immediately at their luminal TMD exits (STX16 …VKSR, VTI1A …VRRH, VAMP4 …MKYRT), while biochemical reconstitutions of intracellular 4-TMD vacuolar SNAREs stall prior to fusion on simple phosphatidylcholine/phosphatidylserine (PC/PS) bilayers that readily support neuronal 2-TMD fusion [18]. Whether these evolutionary sequence signatures and biochemical arrest phenotypes arise from a common biophysical mechanism has not been tested.

Here we combine pan-eukaryotic comparative genomics across 3,285 non-redundant SNAREs from 229 species with explicit-membrane CHARMM36m all-atom and Martini 3 dual-bilayer CG simulations locked to verified canonical human sequences. Our findings refute pure protein-channel conduction across both topologies, clarify the division of labor between intra-TMD packing cores and terminal gating boundaries, and establish that 4-TMD intracellular rings function as self-braking protein collars that prevent premature bulk-lipid invasion.

## Results

### Pan-Eukaryotic Co-evolution of SNARE TMD Stoichiometry and Terminal Charge Is Orthogonal to Monomeric Thickness Sorting

To test whether fusion-pore gating imposes evolutionary constraints distinct from single-helix organelle sorting, we curated 3,285 non-redundant full-length SNAREs across 229 species spanning nine eukaryotic clades alongside three verified tail-anchored Asgard archaeal prototypic SNAREs (*Candidatus Heimdallarchaeota* HPS1/PWI47941, HPS2/OLS22354, and RMG36020) [10, 11] (**Fig. 1** and *SI Appendix*, Table S1). Among pathway-assigned TMD-bearing SNAREs (N = 2,557), reproducing the monomeric membrane-thickness axis (TMD Ile% − Phe%) [20] cleanly separated thin-membrane ER/early-Golgi 4-TMD SNAREs (+8.20%, N = 778) from late-secretory SNAREs (Z = +18.92, P = 8.41e-80, two-sided Mann–Whitney *U* test; **Fig. 1A**). However, endosomal/TGN/vacuolar 4-TMD SNAREs (+16.92%, N = 534) and basal plasma-membrane 2-TMD SNAREs (+18.98%, N = 761) differed by only 2.06 percentage points along this monomeric hydropathy axis, despite operating under distinct 1v:3t versus 1v:1t complex stoichiometries.

**Fig. 1.**
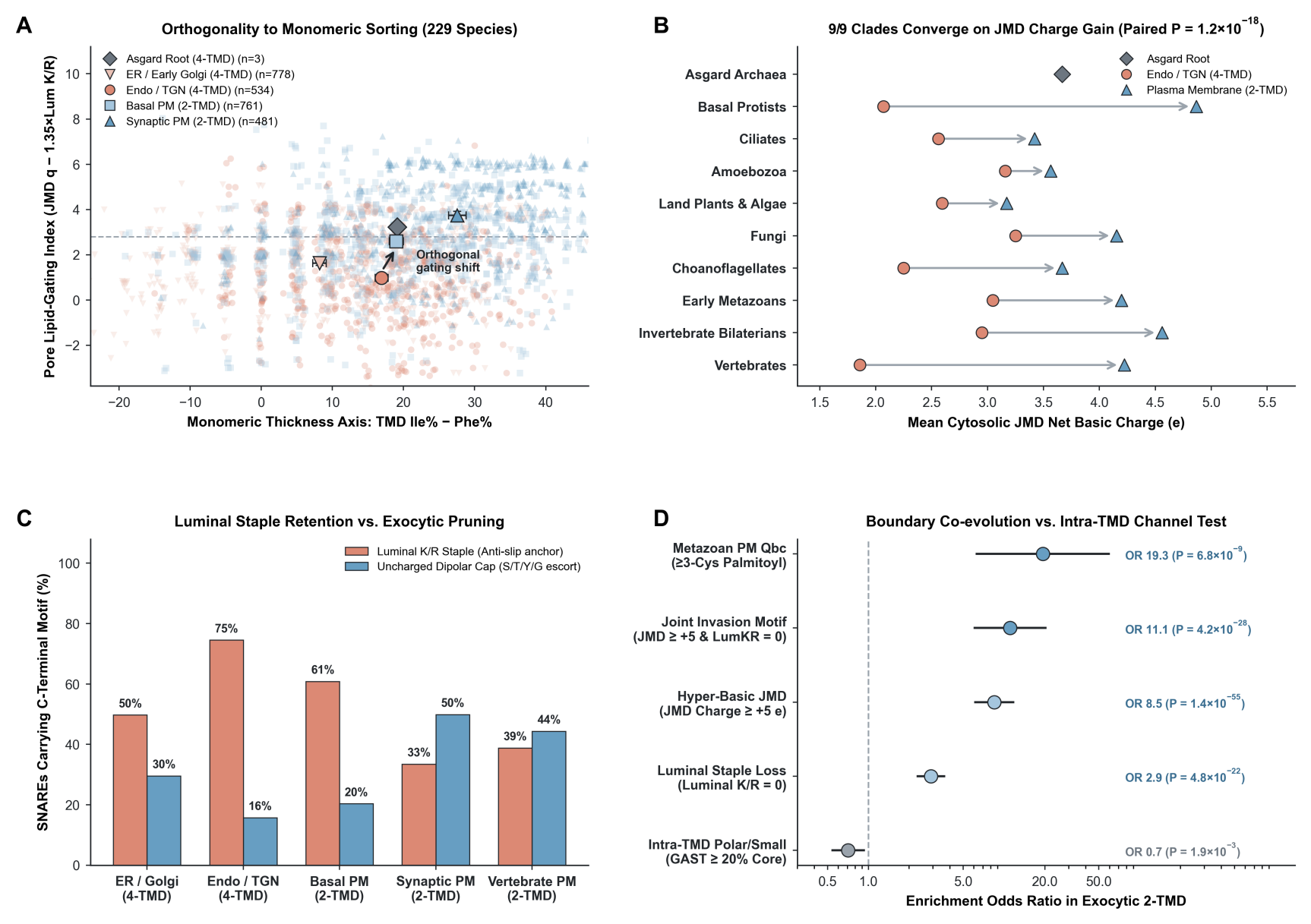
Pan-eukaryotic co-evolution of SNARE transmembrane stoichiometry, cytosolic juxtamembrane charge, and juxta-luminal basic staples. (*A*) Orthogonality between the monomeric membrane-thickness sorting axis (TMD Ile% - Phe%) and the collective pore lipid-gating index (JMD q - 1.35 × Luminal K/R) across 3,285 non-redundant SNAREs from 229 species spanning Asgard archaeal root, ER/early-Golgi 4-TMD, endosomal/TGN/vacuolar 4-TMD (salmon-coral), basal plasma-membrane (PM) 2-TMD, and synaptic PM 2-TMD (sky-blue) guilds (large symbols and error bars denote guild centroids ± 95% CI). (*B*) Lineage-paired convergence of mean cytosolic JMD net basic charge (e) across nine major eukaryotic clades comparing endosomal/TGN 4-TMD SNAREs against PM 2-TMD SNAREs (paired *P* = 1.2 × 10^−18^), shown alongside the Asgard archaeal root. (*C*) Percentage of SNARE orthologs carrying juxta-luminal Lys/Arg anti-slip staples versus uncharged dipolar C-terminal caps (S/T/Y/G lipid-escort motifs) across intracellular 4-TMD, exocytic 2-TMD, and vertebrate PM 2-TMD guilds. (*D*) Forest plot of enrichment odds ratios (OR, log scale; horizontal bars indicate 95% CI from Fisher’s exact tests) in exocytic 2-TMD SNAREs for metazoan PM Qbc central palmitoyl-cysteine clusters (≥ 3 Cys), the joint lipid-invasion motif (JMD *q* ≥ +5e and Luminal K/R = 0), hyper-basic JMD (*q* ≥ +5e), and luminal staple loss (Luminal K/R = 0), contrasted against intra-TMD small/polar core content (G/A/S/T ≥ 20%).

By contrast, projecting the same sequences onto multi-SNARE junction boundary traits—cytosolic 12-residue JMD net basic charge (JMD_*q*_) and 6-residue juxta-luminal Lys+Arg count (LumKR)—split 4-TMD intracellular from 2-TMD plasma-membrane fusogens with high statistical power (**Fig. 1A–D**). While transitioning between 4-TMD compartments from ER/early Golgi to endosome/TGN left cytosolic JMD_*q*_ unchanged (+2.56 e versus +2.65 e) and enriched luminal Lys/Arg staples from 49.7% to 74.5% (LumKR ≥ 1), the transition from endosomal/TGN 4-TMD to plasma-membrane 2-TMD exocytic functional classes (N = 1,242) elevated mean JMD_*q*_ to +3.73 e (basal) and +4.46 e (synaptic; combined Z = +15.46, P = 6.40e-54) while pruning luminal Lys/Arg staples down to 33.5% in synaptic SNAREs (Z = −10.63, P = 2.22e-26). Consequently, a joint lipid-invasion motif combining hyper-basic cytosolic JMDs (JMD_*q*_ ≥ +5) with unstapled luminal tips (LumKR = 0) occurred in 19.6% (243/1,242) of plasma-membrane 2-TMD SNAREs but was strongly suppressed to 2.1% (11/534) in endosomal/TGN 4-TMD SNAREs (OR = 11.09, two-sided Fisher’s exact P = 4.19e-28; **Fig. 1D**). In parallel, metazoan plasma-membrane Qbc-SNAREs (SNAP25/SNAP23 homologs) acquired central palmitoylation clusters (≥ 3 Cys within 20 residues) in 82.9% (34/41) of sequences compared with 18.4% (7/38) in non-metazoan soluble Sec9/SNAP33 homologs (OR = 19.32, P = 6.77e-09; *SI Appendix*, Table S1) [7].

Two phylogenetic controls confirmed that this divergence is independent of vertebrate genome oversampling. First, collapsing paralogs within each organism to a single species mean across 160 matched species encoding both functional classes yielded a consistent within-species shift of ΔJMD_*q*_ = +1.49 *e* (131/155 non-tied species positive; paired Wilcoxon Z = +8.82, P = 1.16e-18) and a −21.0 percentage-point reduction in luminal Lys/Arg retention (107/149 species showing loss; Z = +5.76, P = 8.31e-09). Second, clade-stratified Cochran–Mantel–Haenszel (CMH) tests across all nine eukaryotic clades preserved high within-clade association for hyper-basic JMDs (common OR = 7.06, P = 2.57e-34), luminal staple loss (common OR = 2.39, P = 1.34e-11), and the joint motif (common OR = 8.01, P = 3.34e-11). Positive JMD charge condensation (ΔJMD_*q*_ > 0) evolved convergently in all nine independent eukaryotic lineages—including ciliates (*Paramecium*/*Tetrahymena*, +0.86 e), land plants (+0.58 e), fungi (+0.90 e), and vertebrates (+2.37 e; sign test P = 0.0039; **Fig. 1B**)—whereas progressive luminal staple pruning (90.7% to 58.2% in early metazoans, 42.2% in invertebrate bilaterians, 20.0% in vertebrates) coincided with replacement by uncharged dipolar C-terminal caps (Ser/Thr/Tyr/Gly; 15.7% in endosomal/TGN 4-TMD versus 49.9% in synaptic 2-TMD; **Fig. 1C**). Furthermore, intra-TMD small/polar residue content (Gly+Ala+Ser+Thr) was slightly lower in synaptic 2-TMD SNAREs (15.9%) than in endosomal/TGN 4-TMD (17.0%, Z = −3.11, P = 1.86e-03) or Asgard archaeal SNAREs (29.3%), arguing against evolutionary selection for a hydrophilic proteinaceous ion-channel lining (**Fig. 1D**) [11].

### All-Atom Explicit-Membrane Dynamics Argue Against Pure Proteinaceous Conduction Across Both 2-TMD and 4-TMD Barrels While Verifying Luminal Salt-Bridge Stapling

To test directly whether forced target-membrane SNARE barrels can sustain a water-conducting protein pore, we constructed explicit POPC bilayer systems in CHARMM36m with TIP3P water (310 K, 0.15 M NaCl) using UniProt-verified canonical human C-terminal sequences (**Fig. 2A** and *SI Appendix*, Table S2). Whereas neuronal STX1A (Q16623, pore-facing Ile269/Gly276/Ile283 register oriented inward) and non-neuronal exocytic STX4 (Q12846, SNAP23 partner) form symmetric hexameric (C6) single-ring barrels of radius R ~ 10.0 Å (Cα-ring radius; ~3 Å van der Waals lumenal constriction) (*SI Appendix*, Fig. S1), assembling five copies of the human TGN target triad (STX16 O14662, VTI1A Q96AJ9, STX6 O43752; 15 TMDs) into a single contiguous ring would expand the lumen beyond 40 Å and trap an intact lipid bilayer plug (**Fig. 2A**). Packing the 15 TGN helices into a concentric 5 + 10 architecture—five inner STX16 (Qa) helices (R_in_ ≈ 9.8–10.2 Å) flanked by ten outer VTI1A (Qb) and STX6 (Qc) helices (R_out_ ≈ 20.4 Å)—yields the only sterically viable sub-nanometer protein lumen comparable to 2-TMD barrels.

**Fig. 2.**
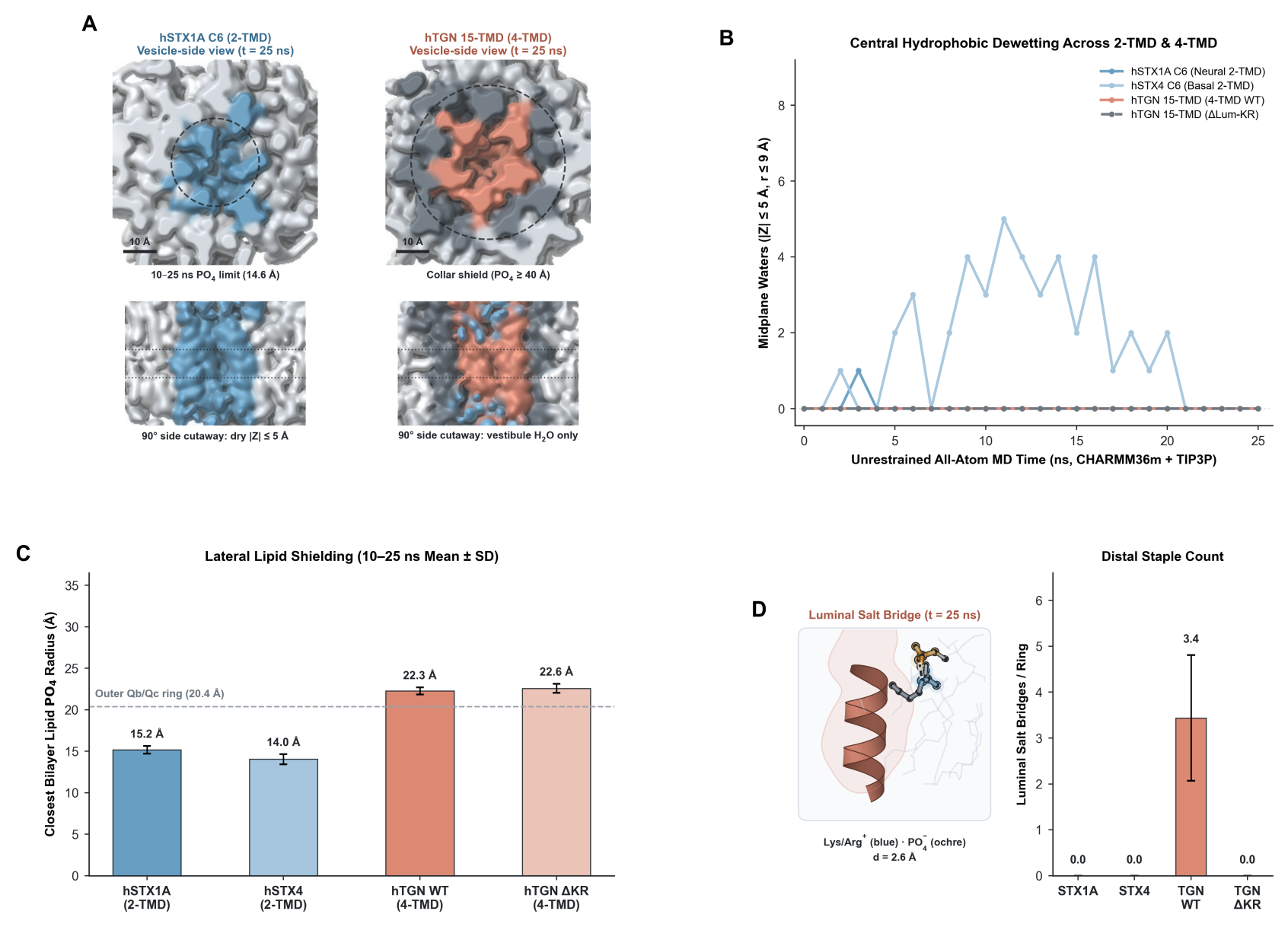
All-atom CHARMM36m simulations rule out water-conducting pure proteinaceous SNARE channels while demonstrating outer-ring lipid shielding and juxta-luminal salt bridges in 4-TMD collars. (*A*) *Top*: Orthographic vesicle-facing views (*t* = 25 ns) of smooth 3D Gaussian electron-density surfaces (σ ≈ 1.8 Å) for forced proteinaceous barrels of synaptic 2-TMD hSTX1A C6 (sky-blue) and intracellular 4-TMD hTGN 15-TMD WT (inner five STX16 Qa helices, salmon-coral; outer ten VTI1A Qb and STX6 Qc helices, cool slate), overlaid with time-averaged (10–25 ns) central-slab phospholipid PO_4_ exclusion contours (dashed circles). *Bottom*: 90^°^ axial side cutaways (front half removed) displaying upper and lower TIP3P water vestibules separated by a dry central hydrophobic vapor lock (0 H_2_O within |Z| ≤ 5 Å). (*B*) Unrestrained all-atom MD time courses (CHARMM36m + TIP3P, 310 K, 1 bar; 25 ns across all four assemblies) of central midplane water count (|Z| ≤ 5 Å, *r* ≤ 9 Å) across neural 2-TMD (hSTX1A C6), basal 2-TMD (hSTX4 C6), intracellular 4-TMD WT (hTGN 15-TMD), and luminal-staple-ablated 4-TMD (hTGN ΔLum-KR) assemblies. (*C*) Equilibrium closest radial approach of full-leaflet lipid PO_4_ headgroups (Å), demonstrating lateral steric lipid exclusion beyond the outer Qb/Qc helix ring (20.4 Å, dashed line) in 4-TMD collars. (*D*) *Left*: Hybrid 3D vector α-helix ribbon (salmon-coral, enclosed within a 13%-opacity real-space van der Waals volume contour) and ball-and-stick close-up (*t* = 25 ns) of a juxta-luminal Lys/Arg^+^ terminal nitrogen (sky-blue) forming a direct salt bridge (dashed line, *d* = 2.6 Å) with a distal-leaflet phospholipid PO_4_^−^ oxygen (ochre; neighboring POPC chains in pale gray). *Right*: Equilibrium distal luminal salt-bridge (“staple”) count per ring (mean ± SD; hTGN WT = 3.4 ± 1.4) across STX1A, STX4, TGN WT, and TGN ΔKR.

Although preliminary 200 ns Martini 3 CG single-bilayer trajectories retained coarse-grained water beads inside all barrels due to the 4:1 isotropic bead representation (*SI Appendix*, Fig. S2) [12, 13], 25 ns unrestrained CHARMM36m all-atom trajectories revealed central hydrophobic vapor locking across both 2-TMD and 4-TMD protein cores (**Fig. 2B**) [14–17]. In the neuronal hSTX1A C6 barrel, despite stable backbone geometry (R_Cα_ = 10.00 ± 0.16 Å, maximum inter-helix gap 10.98 Å over 10–25 ns), the 14-residue continuous aliphatic TMD span (IMIIICCVILGIVI…) triggered immediate dewetting of the membrane midplane (|Z| ≤ 5 Å), yielding 0.00 ± 0.00 midplane water molecules across all sampled 10–25 ns frames (100.0% dry; full-column ColH2O = 1.25 ± 1.44) while the surrounding lipid PO_4_ perimeter radius approached to 15.18 ± 0.48 Å (**Fig. 2B, C**). Canonical human hSTX4 C6 (Q12846, …VLIAICVSITVVLL…, R_Cα_ = 9.48 ± 0.09 Å) intermittently admitted 1–5 midplane water molecules near its mid-TMD Ser/ Thr (CVSITV) hydroxyls (10–25 ns mean MidH2O = 1.94 ± 1.68, ColH2O = 12.62 ± 5.60), before progressive barrel tightening collapsed central hydration completely to MidH2O = 0 across all final frames (21–25 ns; ColH2O = 5–11 restricted to the pore vestibules) with a surrounding lipid PO_4_ perimeter radius of 14.02 ± 0.62 Å. Crucially, the concentric 15-helix hTGN wild-type (WT) assembly (R_Cα_ = 9.28 ± 0.12 Å) also converged to MidH2O = 0.00 ± 0.00 across 10–25 ns (ColH2O = 2.62 ± 3.55 at the vestibules; **Fig. 2B**). Thus, neither 2-TMD exocytic nor 4-TMD intracellular target complexes sustain a conducting pure-protein aqueous channel at atomic resolution.

Instead, all-atom dynamics highlighted two structural features unique to the 4-TMD concentric collar (**Fig. 2C, D**). First, the ten outer VTI1A/STX6 helices sterically displaced bulk bilayer phospholipids outside the outer helix ring (R_out_ ≈ 20.4 Å) throughout the 25 ns trajectory (zero intra-pore lipid phosphates, LipP_in = 0; surrounding lipid PO_4_ perimeter radius 22.25 ± 0.44 Å in hTGN WT and 22.50 ± 0.50 Å in ΔLum-KR, versus 15.18 and 14.02 Å in 2-TMD barrels), mirroring 200 ns CG trajectories in which outer VTI1A helices intercalated inward from 19.64 Å to 13.87 Å whenever inner STX16 helices separated while maintaining 0.0% lipid phosphate entry (*SI Appendix*, Fig. S2). Second, whereas hSTX1A and hSTX4 barrels formed 0 distal leaflet salt bridges (LumSB = 0.00), the conserved juxta-luminal basic tails of hTGN WT (STX16 …VKSR and VTI1A …VRRH) maintained 3.44 ± 1.37 persistent salt bridges per ring (reaching 4–5 staples) with distal-leaflet POPC phosphate oxygens (d ~ 2.8–3.2 Å), which dropped immediately to LumSB = 0.00 ± 0.00 upon alanine substitution in ΔLum-KR (VKSR to VASA, VRRH to VAAH; R_Cα_ = 9.36 ± 0.11 Å, MidH2O = 0.00; **Fig. 2D**).

### Dual-Bilayer *trans*-SNARE Assemblies Reveal Outer-Ring Anionic-Lipid Blockade and Hydrated Cleft Arrest in 4-TMD Junctions

Because fusion pores nucleate between two opposing membranes rather than within a single pre-pierced bilayer, we next assembled dual-bilayer *trans*-JMD–TMD junctions comprising five C5-arranged human SNARE complexes (38 canonical C-terminal residues spanning coiled-coil layers +6/+7/+8, JMD, TMD, and luminal tail) bridging a vesicle slab and a target slab (~22,400–22,900 Martini 3 beads, 100 ns unrestrained NPT production; **Fig. 3A**). To eliminate axial coordinate bias from the 3:1 helix-count asymmetry of 4-TMD junctions (15 target versus 5 vesicle chains), all inter-membrane observables were referenced to the 1:1 symmetric midpoint between the five inner target Qa JMDs and the five opposing vesicular R JMDs over 50–100 ns (*SI Appendix*, Fig. S3).

**Fig. 3.**
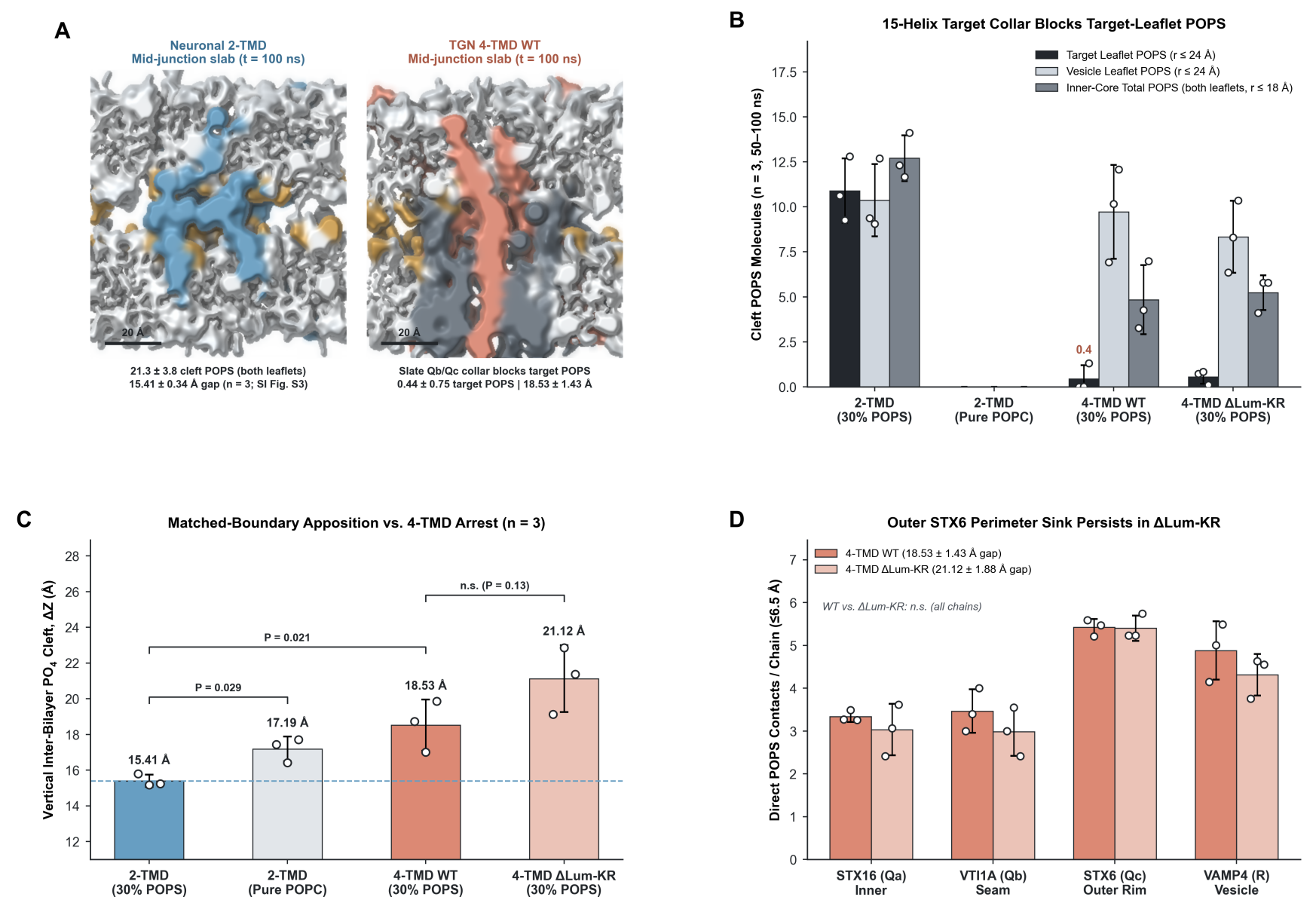
Closed five-complex 4-TMD collars sterically block target-leaflet POPS entry and arrest inter-bilayer apposition across independent dual-bilayer simulations. (*A*) Representative mid-junction orthographic Gaussian electron-density slabs at *t* = 100 ns from unrestrained Martini 3 dual-bilayer *trans*-SNARE simulations (*n* = 3 independent 100 ns replicates per condition; full 0–100 ns convergence traces in *SI Appendix*, Fig. S3), contrasting symmetric cytosolic phosphatidylserine (POPS, ochre) recruitment into the neuronal 2-TMD junction (sky-blue, 21.3 ± 3.8 cleft POPS, 15.41 ± 0.34 Å gap) against target-leaflet POPS blockade by the outer Qb/Qc collar in TGN 4-TMD WT assemblies (salmon-coral and cool slate, 0.44 ± 0.75 target POPS, 18.53 ± 1.43 Å gap). (*B*) Equilibrium cleft POPS occupancy (50–100 ns replicate mean ± SD across *n* = 3 independent seeds; open circles ° denote individual replicate means) resolved into target-leaflet POPS (*r* ≤ 24 Å), vesicle-leaflet POPS (*r* ≤ 24 Å), and inner-core POPS (*r* ≤ 18 Å) across 2-TMD (30% POPS), 2-TMD (pure POPC), 4-TMD WT (30% POPS), and 4-TMD ΔKR (30% POPS) dual-bilayer systems. (*C*) Equilibrium relative opposing cytosolic PO_4_ gap (Å, *n* = 3 replicate mean ± SD; open circles ° show individual replicates) under matched boundary constraints, showing POPS-driven apposition in 2-TMD rings (15.41 ± 0.34 Å) versus stalled hydration arrest in pure-POPC (17.19 ± 0.69 Å) and closed 4-TMD WT collars (18.53 ± 1.43 Å), with persistent arrest in 4-TMD ΔLum-KR (21.12 ± 1.88 Å; *P* = 0.031 vs. 2-TMD, *P* = 0.13 vs. 4-TMD WT). (*D*) Direct POPS contacts per chain (≤ 6.5 Å, *n* = 3 replicate mean ± SD with individual replicate circles °) resolved across STX16 (Qa, inner), VTI1A (Qb, seam), STX6 (Qc, outer rim), and VAMP4 (R, vesicle) in 4-TMD WT versus 4-TMD ΔLum-KR, confirming outer STX6 perimeter sequestration across both WT and ΔLum-KR.

Comparing neuronal 2-TMD (STX1A–VAMP2, 5v:5t) junctions in matched anionic benchmark bilayers (45:25:30 POPC:POPE:POPS cytosolic leaflets; 75:25 POPC:POPE non-cytosolic leaflets; *n* = 3 independent 100 ns replicates per condition) against neutral 100% POPC control bilayers demonstrated that cytosolic polybasic JMDs alone do not spontaneously compress the fusion cleft without anionic lipids (**Fig. 3B, C** and *SI Appendix*, Fig. S3). In 100% POPC bilayers, unscreened polybasic JMDs retained 123.09 ± 8.58 water beads within the central cleft (*r* ≤ 20 Å, |*z*| ≤ 10 Å) and held opposing cytosolic PO_4_ planes at a 17.19 ± 0.69 Å vertical separation. Introducing 30% cytosolic POPS enabled symmetric recruitment of 10.90 ± 1.79 target-leaflet and 10.37 ± 2.01 vesicle-leaflet POPS molecules (21.27 ± 3.75 total within *r* ≤ 24 Å; 12.70 ± 1.27 total across both leaflets within the *r* ≤ 18 Å inner core), expelling 13.95 cleft water beads (109.14 ± 4.71 remaining, −11.3%) and pulling opposing cytosolic PO_4_ planes down to 15.41 ± 0.34 Å (15.18–15.80 Å across replicates; two-sided Welch’s *t*-test *P* = 0.029; **Fig. 3B, C**).

Replacing the neuronal ring with the canonical human TGN 4-TMD ring (STX16+VTI1A+STX6–VAMP4, 5v:15t) under identical 30% POPS composition produced a reproducible topological arrest across all three replicates (**Fig. 3B, C**). On the vesicle side, where five VAMP4 helices lack outer Qb/Qc neighbors, the cytosolic VAMP4 JMD still recruited 9.72 ± 2.61 POPS molecules (4.88 ± 0.68 direct contacts per chain). On the opposing target membrane, however, the 15-helix concentric STX16/VTI1A/STX6 collar suppressed cleft POPS entry (*r* ≤ 24 Å) by 96.0%, from 10.90 ± 1.79 to 0.44 ± 0.75 molecules (two-sided Welch’s *P* = 0.0040): rather than entering the cleft, target-leaflet POPS accumulated externally around the *r* ≈ 28–35 Å outer STX6 perimeter (5.42 ± 0.19 contacts per chain, versus 3.47 ± 0.51 on VTI1A and 3.34 ± 0.13 on inner STX16; **Fig. 3D**). Deprived of target-leaflet anionic lipids, inner-core total POPS occupancy (*r* ≤ 18 Å) fell by 61.9% (4.84 ± 1.92 versus 12.70 ± 1.27 molecules; Welch’s *P* = 0.0063), and opposing bilayers stalled at an 18.53 ± 1.43 Å vertical cytosolic PO_4_ gap (17.01–19.86 Å, zero overlap with 2-TMD replicates; +3.12 Å wider than neuronal 2-TMD, two-sided Student’s *t*-test *P* = 0.021, Welch’s *P* = 0.057).

Mutating the conserved juxta-luminal C-terminal Lys/Arg residues across the 4-TMD complex (ΔLum-KR: STX16 VKSR to VASA, VTI1A VRRH to VAAH, VAMP4 MKYRT to MAYAT; cytosolic JMDs unchanged) did not relieve this pre-fusion brake (**Fig. 3B–D**). Eliminating luminal basic anchors neither admitted target-leaflet POPS (0.56 ± 0.39 vs. 0.44 ± 0.75 molecules in WT, Welch’s *P* = 0.83; *P* = 0.0076 versus 2-TMD) nor significantly altered the arrested cytosolic PO_4_ gap (21.12 ± 1.88 Å vs. 18.53 ± 1.43 Å in WT, Welch’s *P* = 0.13; +5.72 Å wider than 2-TMD, *P* = 0.031). Pre-fusion docking arrest is therefore governed primarily by the upstream 15-helix steric collar rather than luminal tethering, consistent with juxta-luminal Lys/Arg motifs acting downstream as one-way electrostatic ratchets against C-terminal pull-through during post-stalk pore opening—and explaining why exocytic evolution coupled juxta-luminal Lys/Arg pruning with Qb/Qc TMD loss (**Fig. 1**).

### Quantitative Retrodiction of Luminal Charge Inhibition and Organellar Liposome Arrest Defines Two Biophysical Fusion Regimes

Integrating our evolutionary and multiscale simulation data resolves two long-standing experimental anomalies in SNARE biophysics without invoking post-hoc parameters (**Fig. 4**). First, in chromaffin-cell capacitance recordings, Ngatchou et al. [22] showed that appending a single positively charged lysine (+1K) to the luminal C-terminus of neuronal VAMP2 suppresses exocytic burst amplitude by ~75–80%, while adding two lysines (+2K) nearly abolishes secretion due to the ~70 kJ/mol energetic penalty of pulling hydrated basic residues across the distal leaflet headgroup plane during proteolipidic pore nucleation. Mapping this experimental inhibition curve against our 229-species genomic distribution explains why 74.5% of endosomal/TGN 4-TMD SNAREs naturally retain LumKR ≥ 1 (+2 to +3 in human STX16, VTI1A, and VAMP4), whereas vertebrate plasma-membrane 2-TMD SNAREs pruned luminal basic residues down to 20.0% and substituted uncharged dipolar lipid-escort caps (49.9% in synaptic functional classes; **Fig. 4A**): the distal anchor that blocks sub-millisecond 2-TMD exocytosis serves in 4-TMD organelles as an anti-slip staple maintaining vertical register of the 15-helix collar (**Figs. 2D and 3D**).

**Fig. 4.**
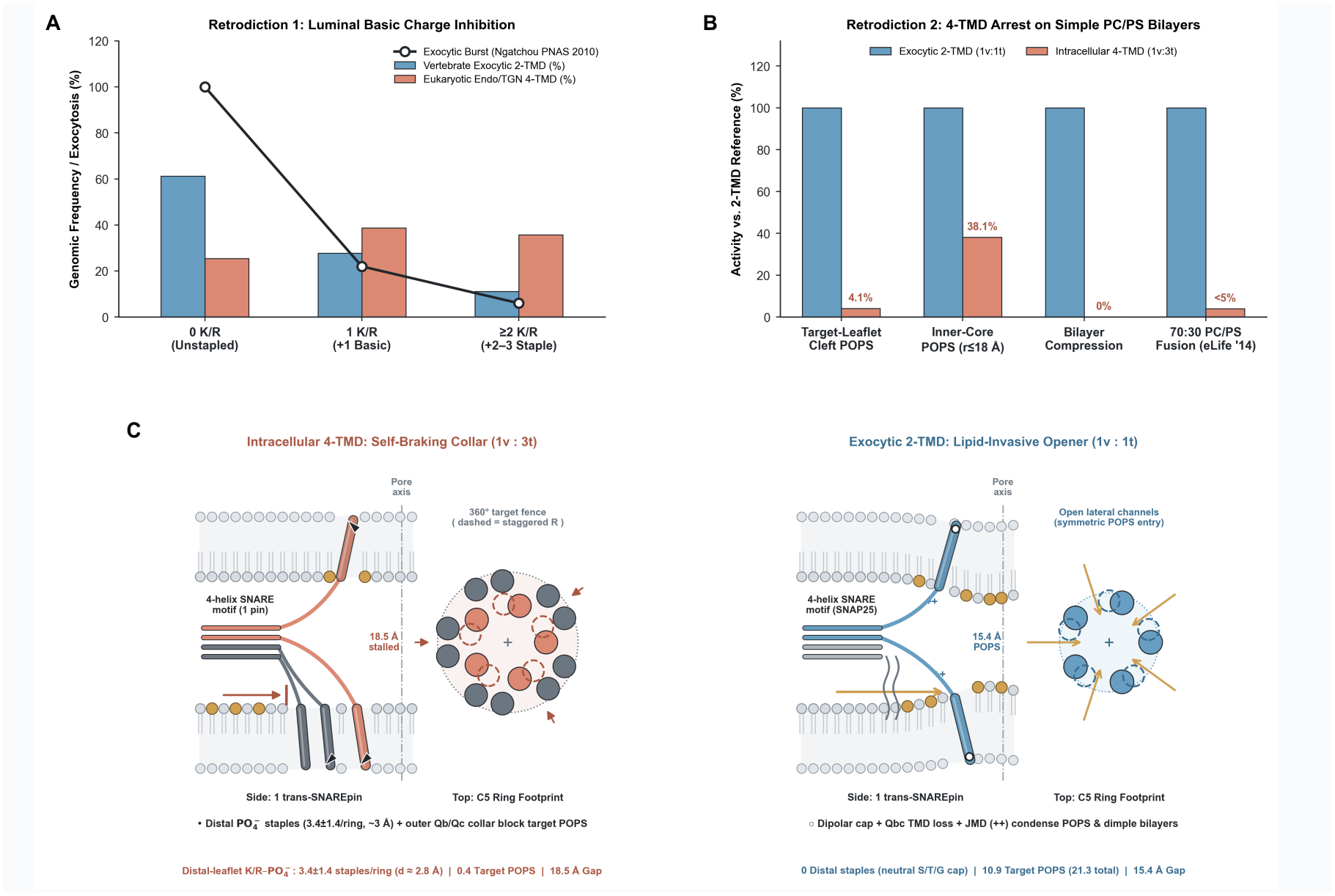
Quantitative retrodiction of classical fusion-arrest experiments and architectural division of labor between 4-TMD self-braking collars and 2-TMD lipid-invasive pores. (*A*) Quantitative retrodiction of chromaffin-cell exocytic burst inhibition upon appending +1 or +2 basic Lys residues to the luminal C-terminus of VAMP2 (Ngatchou et al. [22], line plot), overlaid with genomic frequencies (%) of 0, 1, and ≥ 2 juxta-luminal Lys/Arg staples in vertebrate exocytic 2-TMD versus eukaryotic endosomal/TGN 4-TMD SNAREs. (*B*) Quantitative retrodiction of intracellular 4-TMD fusion arrest on simple 70:30 PC/PS proteoliposomes (Zick et al. [18]), comparing target-leaflet cleft POPS, inner-core POPS (*r* ≤ 18 Å), inter-bilayer compression, and reconstituted PC/PS fusion activity normalized to the exocytic 2-TMD reference (%). (*C*) Orthogonal two-view biophysical schematic contrasting intracellular 4-TMD self-braking collars (1v:3t, left, salmon-coral and cool slate) with exocytic 2-TMD lipid-invasive openers (1v:1t, right, sky-blue). Each regime pairs a single *trans*-SNAREpin side bifurcation view (a cytosolic four-helix coiled-coil bundle splitting non-coaxially at the neck into one vesicle R-SNARE TMD and either three target TMDs anchored directly to the distal (non-cytosolic) leaflet PO_4_^−^ headgroup plane (3.4 ± 1.4 staples/ring, *d* ≈ 2.8 Å; 0.4 target POPS; 18.5 Å gap) by luminal Lys/Arg^+^ or a single Qa TMD assisted by palmitoylated Qbc linkers, hyper-basic JMD condensers, and neutral C-terminal dipole caps; 0 distal staples, 10.9 target POPS [21.3 total], 15.4 Å gap) with a five-complex circular footprint top view illustrating azimuthally staggered vesicle R helices and 360^°^ target-leaflet POPS blockade (ochre) versus open lateral POPS invasion channels.

Second, in chemically defined proteoliposome reconstitutions, Zick et al. [18] demonstrated that whereas neuronal 2-TMD SNAREs drive efficient lipid and content mixing on 70:30 PC/PS bilayers, physiological concentrations of organellar multi-target-TMD SNAREs (such as yeast vacuolar complexes) complete *trans*-SNARE complex assembly on 70:30 PC/PS liposomes yet stall near zero lumenal fusion unless supplemented with small-headgroup non-bilayer lipids or tethering/chaperone cofactors [18, 19]. Our dual-bilayer trajectories provide a direct structural mechanism for this PC/PS arrest (**Fig. 4B**): 30% POPS readily enters both leaflets of a 5v:5t 2-TMD junction (21.3 ± 3.8 cleft molecules, 15.41 ± 0.34 Å gap) to prime stalk nucleation, but is sterically barred from the target leaflet of a closed 5v:15t 4-TMD junction (0.44 ± 0.75 target-leaflet molecules, 18.53 ± 1.43 Å stalled gap). Together, these traits partition eukaryotic fusogens into a self-braking intracellular 4-TMD collar and a lipid-invasive exocytic 2-TMD opener (**Fig. 4C**).

## Discussion

By uniting pan-eukaryotic evolutionary statistics with explicit-membrane all-atom and dual-bilayer CG dynamics, this study reframes the relationship between SNARE transmembrane stoichiometry and fusion-pore mechanics. Historically, multi-helix transmembrane barrels were proposed as water-conducting gap-junction-like channels for neuronal exocytosis [3], a view subsequently superseded in synaptic systems by proteolipidic pore models [4–6, 23, 24]. A plausible counter-hypothesis was that ancestral 4-TMD intracellular complexes —which pack three times as many target-membrane helices per complex—might instead realize the pure proteinaceous channel mechanism. Our CHARMM36m all-atom trajectories argue against pure protein-lined conduction in both topologies: forced target-membrane barrels of neuronal hSTX1A, non-neuronal exocytic hSTX4, and concentric 15-helix hTGN (STX16/VTI1A/STX6) all undergo central hydrophobic vapor locking (MidH2O = 0; **Fig. 2B**, retaining compact Cα-ring radii of 9.3–10.0 Å without radial barrel expansion) [14, 15]. Consequently, lipid reorganization is required to establish a conducting fusion pore across eukaryotic pathways, making lateral phospholipid access to the *trans*-SNARE junction the rate-controlling structural variable.

Recent comparative work by Baumann, Pulido-Quetglas, and Fasshauer [20] demonstrated that hydrophobic transmembrane domain composition—most notably isoleucine-versus-phenylalanine balance— aligns monomeric SNAREs with the thickness and lipid-packing properties of distinct organelle membranes during subcellular sorting. While monomeric hydrophobic matching accounts for organelle localization, it should not be over-extrapolated to collective fusion-pore gating: when multiple SNARE complexes converge at a *trans* junction, outer-helix steric shielding (VTI1A/STX6) and juxta-luminal Lys/Arg+ side chains anchored directly to the distal (non-cytosolic) leaflet PO4- headgroup plane (3.4 ± 1.4 salt-bridge staples per target ring at d ≈ 2.8 Å, paired with VAMP4 staples on the opposing vesicle distal leaflet) govern lateral anionic-lipid access and inter-bilayer apposition.

Our data also clarify the functional division of labor between the intra-TMD hydrophobic core and its membrane-water boundaries, offering a proteolipidic reinterpretation of classical tryptophan-scanning experiments [3]. Even when the small and polar intra-TMD residues originally proposed to line an aqueous STX1A barrel (Ile269, Gly276, Ile283) are oriented directly toward the central axis, explicit TIP3P water vacates the central midplane to leave a dewetted hydrophobic core within nanoseconds (**Fig. 2B**) [3, 14, 15], and pan-eukaryotic synaptic 2-TMD SNAREs exhibit slightly reduced—rather than enriched—intra-TMD Gly/Ala/Ser/Thr content alongside elevated beta-branched Ile/Val stiffness compared with endosomal/TGN 4-TMD fusogens (**Fig. 1D**). These observations indicate that conserved small intra-TMD notches did not evolve to carve out an aqueous channel lumen; instead, they provide knobs-into-holes inter-helical packing grooves during terminal *trans*-to-*cis* zippering and local conformational hinges (Gly276 and 280-ASTVGG-285 in STX1A; CVSITV in STX4) that permit strong helix tilting around a curved proteolipidic rim. From an evolutionary standpoint, non-neuronal exocytic STX4 represents a revealing mechanistic intermediate: although its membrane-boundary architecture has already transitioned to the 2-TMD exocytic regime (partnering with SNAP23, lacking an outer Qb/Qc collar or luminal K/R staples, and concentrating a +6 polybasic JMD), its TMD core retains an ancestral CVSITV polar-flexibility notch closer to intracellular Endo/TGN helices than to the continuous 14-residue aliphatic span of ultrafast synaptic STX1A. Consequently, hSTX4 exhibits marginal-gate wetting fluctuations (1–5 transient midplane waters over 5–20 ns) before collapsing to MidH2O = 0 across 21–25 ns as the barrel tightens—underscoring that intra-TMD polar notches soften the dewetting threshold without sustaining a pure proteinaceous channel. Because tryptophan indole rings preferentially anchor at lipid glycerol-carbonyl interfaces and introduce bulky steric clashes, substituting mid-TMD positions with Trp is likely to stiffen helical tilt, impair tight intramembrane packing, and elevate the barrier for lipid headgroup reorientation—attenuating nascent pore conductance without implying a pure protein-lined tube [4]. Thus, whereas intra-TMD hydropathy (Ile versus Phe) tunes monomeric organelle sorting and mechanical force transmission [20], multi-SNARE fusion-pore gating is governed orthogonally at the cytosolic JMD and juxta-luminal exit boundaries (**Fig. 4C**).

Why, then, did eukaryotic evolution preserve four tail-anchored helices and luminal Lys/Arg pins across intracellular organelles while repeatedly condensing cytosolic JMD positive charge (9/9 clades) and eliminating Qbc TMDs and luminal pins at the plasma membrane (**Fig. 1**)? Within the crowded cytoplasm, endosomes, Golgi cisternae, and transport carriers undergo frequent collisions; if *trans*-SNARE zippering on bulk PC/PS membranes sufficed to trigger immediate lipid-stalk formation, unregulated fusion or lytic content leakage would pose a persistent hazard [18, 19]. Retaining 1v:3t 4-TMD stoichiometry converts a five-complex ring into a concentric 15-helix target-membrane fence that sequesters bulky POPS outside the perimeter while luminal Lys/Arg–phosphate salt bridges lock helical register, arresting opposing bilayers at an ~18.5 Å hydrated docking gap (**Fig. 3**). In effect, 4-TMD crowding decouples mechanical membrane docking (*trans*-SNARE zippering) from lipid-pore nucleation. Conversely, regulated plasma-membrane secretion demands sub-millisecond pore opening upon Ca^2+^ influx within densely scaffolded active zones where bulky lipid-modifying enzymes cannot easily access the fusion neck. Deleting Qb/Qc TMDs (SNAP25/SNAP23), pruning luminal Lys/Arg brakes, and concentrating +5 to +6 cytosolic JMD charges removes the intrinsic membrane barrier—rendering 2-TMD rings constitutively competent to condense bulk POPS/PIP_2_ (15.4 Å apposition) while relocating safety clamping to fast cytosolic regulatory clamps [2]. This functional divergence aligns directly with large-scale all-atom simulations of neuronal synaptic junctions showing that *trans*-SNARE JMD–TMD clusters catalyze stalk and pore nucleation by acting as a ‘local detergent’ that exposes hydrophobic acyl chains into the polar inter-membrane interface [23, 24]: exocytic 2-TMD rings remove Qbc TMDs and distal K/R anchors to maximize this local detergent activity, whereas intracellular 4-TMD collars deploy outer Qb/Qc steric shielding and distal K/R ratchets to suppress premature lipid perturbation.

Several scope boundaries warrant explicit emphasis. First, our 25 ns all-atom barrel simulations and 100 ns dual-bilayer Martini 3 trajectories employ isolated 38-residue C-terminal constructs (+6/+7/+8 layers, JMD, TMD, and luminal tail) under matched N-terminal harmonic zippering springs rather than full-length cytoplasmic SNARE motifs. In intact complexes, the bulky ~2.2 nm four-helix coiled-coil bundles radiating around the junction periphery impose additional steric wedging that widens peripheral bilayer spacing while transmitting continuous N-to-C zippering torque; accordingly, absolute inter-membrane gaps here represent reduced-model metrics under standardized boundary constraints, whereas leaflet-specific POPS exclusion (0.44 ± 0.75 versus 10.90 ± 1.79 molecules) and the *relative* 4-TMD versus 2-TMD gap shift (+3.12 Å in WT, +5.72 Å in ΔLum-KR) isolate the intrinsic membrane-embedded barrier—providing a necessary baseline prior to full-length SNARE-motif and enhanced-sampling free-energy (Δ*G*‡) studies [16, 23]. Cross-scale validation nevertheless demonstrates that Martini 3 over-hydration of narrow hydrophobic pores (*SI Appendix*, Fig. S2) is corrected by CHARMM36m TIP3P validation (**Fig. 2**), while lateral steric exclusion of POPS by the outer VTI1A/STX6 ring holds consistently across both force fields. Placing Qa (STX16) on the inner tier and Qb/Qc (VTI1A/STX6) on the outer tier preserves direct topological comparability with the Qa–R zippering core of 2-TMD complexes [25] while satisfying the steric requirement that 15 target-membrane helices cannot pack into a single nascent-pore ring without expanding beyond ~4 nm in diameter; crucially, the lateral lipid-exclusion and distal-anchor braking regime reflects twofold concentric crowding and conserved distal K/R motifs shared across Qa and Qb rather than a single radial helix permutation, as confirmed by spontaneous outer-helix intercalation without lipid entry in unrestrained single-bilayer trajectories (*SI Appendix*, Fig. S2). Likewise, our trajectories quantify the pre-fusion *trans*-junction docking brake, whereas the downstream energy barrier imposed by distal K/R pins on post-stalk hemifusion-diaphragm rupture [22] remains an important subject for future enhanced-sampling free-energy studies. Second, establishing that closed five-complex 4-TMD collars self-arrest on bulk PC/PS membranes defines a clear mechanistic question for intracellular trafficking: how do endosomal and TGN junctions release this intrinsic brake when cargo transfer is licensed? Two non-exclusive physical routes are poised to bypass 15-helix target crowding—either nucleating lipid mixing via smaller, laterally open *trans*-SNARE sub-assemblies prior to closed-ring oligomerization, or enzymatically remodeling junctional lipids and juxtamembrane S-acylation states coupled to multisubunit tethers (HOPS, GARP) and Sec17/alpha-SNAP wedges [18, 19]. Dissecting how oligomeric assembly order and local lipid/post-translational switches unlock the 4-TMD collar provides a direct framework for future quantitative reconstitution and simulation studies.

To isolate intrinsic stoichiometric and terminal-charge effects under controlled anionic charge density (30 mol% cytosolic POPS), our dual-bilayer comparisons employed a standardized PC/PE/PS benchmark bilayer (matching classical reconstituted proteoliposome assays) rather than organelle-specific sterol or phosphoinositide mixtures, and focused on closed five-complex collars [18, 19]. How organelle-tailored membrane compositions and early sub-ring assemblies—such as binary or low-copy *trans*-SNARE pairs formed prior to ring closure— modulate or bypass this steric brake warrants dedicated investigation [5, 21].

## Materials and Methods

### Pan-Eukaryotic and Asgard Archaeal Sequence Analysis

Non-redundant SNARE sequences (N = 3,285 across 229 eukaryotic and 3 Asgard archaeal species) were curated from UniProtKB/Swiss-Prot and TrEMBL [29] and classified into 4-TMD (ER/early Golgi, Endo/TGN/ vacuole) and 2-TMD (basal PM, synaptic PM) functional classes following established phylogenetic nomenclature [10, 11]. Transmembrane boundaries were identified using Kyte–Doolittle hydropathy windows (19 aa) anchored to the conserved +6/+7/+8 zero-layer-referenced coiled-coil register [9, 25]. From each verified tail-anchored sequence, we computed intra-TMD Ile − Phe enrichment [20], G/A/S/T polar-notch fraction, net basic charge across the 12-residue cytosolic juxtamembrane domain (JMD_*q*_), distal juxta-luminal Lys+Arg count (LumKR, 1–6 residues C-terminal to the TMD exit), neutral dipolar cap frequency (S/T/Y/G), and Qbc linker cysteine clustering. Two-sided Mann–Whitney U tests, Fisher’s exact tests, and Shannon mutual information were computed across classes; clade-level paired sign tests evaluated convergent JMD_*q*_ elevation across 9 independent eukaryotic lineages. Detailed curation filters are provided in *SI Appendix, SI Materials and Methods*.

### All-Atom Explicit-Membrane Molecular Dynamics (AA1–AA4)

Four canonical human target-membrane TMD–JMD assemblies (hSTX1A Q16623, 38 aa C6; hSTX4 Q12846, 36 aa C6; hTGN 15-TMD concentric 5 STX16 O14662 + 5 VTI1A Q96AJ9 + 5 STX6 O43752 WT and ΔLum-KR mutant STX16 VKSR to VASA, VTI1A VRRH to VAAH) were embedded in explicit POPC bilayers (0.15 M NaCl, TIP3P water) with CHARMM36m [16, 17] and simulated in OpenMM [26] (310 K, 1 bar semi-isotropic Monte Carlo membrane barostat, hydrogen mass repartitioning 1.5 amu, dt = 4.0 fs). Following two-stage CPU energy minimization and stepwise restraint release, unrestrained 25 ns production trajectories were analyzed over the equilibrated 10–25 ns window for inner-ring backbone radius (R_Cα_), heavy-atom van der Waals clearance (*r* _vdW_), midplane (|Z| ≤ 5 Å) and full-column (|Z| ≤ 12 Å) water counts, 6-sector annular bilayer PO_4_ boundary radius (|Z| ≤ 21 Å), and distal-leaflet terminal Lys/Arg side-chain nitrogen to non-cytosolic-leaflet PO_4_ oxygen salt bridges (≤ 4.0 Å).

### Dual-Bilayer Coarse-Grained *trans*-SNARE Simulations (DB1– DB4)

Pentameric (C5) *trans*-SNARE JMD–TMD junctions bridging opposing 14.0 × 14.0 nm bilayers (15.6 nm box height) were parameterized in Martini 3 (martini3001) [12] via martinize2 and packed with insane [28] using matched anionic benchmark leaflets (45:25:30 POPC:POPE:POPS cytosolic vs. 75:25 POPC:POPE distal) or neutral POPC controls (DB2). Identical C-terminal +6/+7/+8 harmonic zippering springs (*k* = 1,000 kJ mol^−1^ nm^−2^) linked opposing Qa and R N-termini across all systems. Simulations were run in GROMACS [27] (310 K v-rescale, 1 bar semi-isotropic c-rescale, dt = 20 fs, 100 ns unrestrained production across n = 3 independent replicates per condition initialized with distinct azimuthal ring orientations 0°/+37°/+73°, independent insane lipid packings, and independent velocity seeds; equilibrated 50–100 ns replicate mean ± SD analysis) using a symmetric 5 Qa–5 R geometric midpoint for cleft hydration, leaflet-resolved POPS counting (r ≤ 24 Å), and relative cytosolic PO_4_–PO_4_ gap measurements (full equations in *SI Appendix, SI Materials and Methods*).

## Data and Code Availability

Curated pan-eukaryotic sequence tables, initial coordinate files, simulation topologies, analysis scripts, and figure-reproduction pipelines are archived in the accompanying study repository and summarized in *SI Appendix*, Tables S1 and S2.

