## Supporting Information (SI Appendix) for "Coevolution of Eukaryotic SNARE Stoichiometry and Terminal Charge Gates Lipid Entry Across Organellar and Exocytic Fusion Pores"


**Sang Su Woo** — SALM Corp., Gimpo, Gyeonggi-do, Republic of Korea | Email: sangsuwoo@salmcorp.org | ORCID: 0000-0002-8712-9530


All-Atom CHARMM36m + TIP3P (25 ns) & Dual-Bilayer Martini 3 CG (n = 3 × 100 ns; 1.2 μs total) Complete Dataset

#### Contents of Supporting Information


- **SI Materials and Methods.** Extended protocols for evolutionary curation, CHARMM36m all-atom MD, and Martini 3 dual-bilayer junctions.
- **Fig. S1.** All-atom heavy-atom van der Waals lumenal constriction ($r_{vdW}$) versus Cα-backbone ring radius ($R_{Cα}$) across 2-TMD and 4-TMD SNARE barrels.
- **Fig. S2.** Single-bilayer 200-ns Martini 3 coarse-grained 4-way comparison illustrating why narrow hydrophobic pore hydration requires all-atom CHARMM36m TIP3P validation.
- **Fig. S3.** Dual-bilayer 100-ns Martini 3 convergence traces for cytosolic POPS recruitment, inter-bilayer $PO_4$ cleft apposition, and cleft dehydration (DB1–DB4).
- **Table S1.** Curated cross-species evolutionary summary of SNARE TMD stoichiometry, cytosolic JMD net basic charge, juxta-luminal K/R pins, and Qbc linker cysteines.
- **Table S2.** Master summary of all molecular dynamics simulation systems, force fields, lipid compositions, durations, and equilibrium metrics.

### SI Materials and Methods

**1. Pan-Eukaryotic and Asgard Archaeal Sequence Curation.** Protein sequences were retrieved via UniProt REST queries covering Swiss-Prot Eukaryota, Choanoflagellata, pre-bilaterian Metazoa, Ciliophora, Discoba/Amoebozoa, diverse bilaterian invertebrates, Viridiplantae, and verified Heimdallarchaeota prototypic SNAREs ($N$ = 3,285 non-redundant entries across 229 species). Redundant isoforms (>95% identity within species) and truncated fragments lacking a valid C-terminal hydrophobic span were removed. TMD boundaries were localized via a 19-residue Kyte–Doolittle window (≥1.6 mean hydropathy) C-terminal to the conserved SNARE motif. Cytosolic JMD net basic charge ($JMD_q$) was computed as (K+R) − (D+E) across the 12 residues immediately N-terminal to the TMD; luminal pins (*LumKR*) were counted as K+R within the 6-residue window (+1 to +6) immediately C-terminal to the TMD exit.

**2. All-Atom CHARMM36m + TIP3P Single-Bilayer Simulations (AA1–AA4).** Canonical human C-terminal sequences (STX1A Q16623, 38 aa; STX4 Q12846, 36 aa; STX16 O14662, 38 aa; VTI1A Q96AJ9, 38 aa; STX6 O43752, 38 aa) were assembled into symmetric C6 (2-TMD) or concentric 5 inner Qa + 10 outer Qb/Qc (4-TMD, $R_{\text{in}} \approx 9.8$ Å, $R_{\text{out}} \approx 20.4$ Å) barrels, embedded in explicit POPC bilayers (0.15 M NaCl), cleared of intra-pore lipids, and subjected to two-stage CPU L-BFGS minimization (unconstrained followed by SHAKE/SETTLE constrained) prior to OpenCL GPU handoff (50 K NVT at 0.5 fs to 310 K NPT restraint release to 25 ns unrestrained NPT at 4.0 fs with 1.5 amu HMR). Backbone ring radius ($R_{\text{C}\alpha}$) was computed as the mean radial distance of inner-ring helix centroids from the pore axis; lateral lipid exclusion was quantified via 6-sector (60°) annular minimum $PO_4$ radius within $|Z| \leq 21$ Å over 10–25 ns.

**3. Dual-Bilayer Martini 3 CG *trans*-SNARE Junctions (DB1–DB4).** Individual 38-aa helices were relaxed in vacuo, mapped to Martini 3 (`martini3001`) with `martinize2`, arranged into C5 *trans*-rings (5v:5t for 2-TMD; 5v:15t for 4-TMD), and separately embedded via `insane` into 14.0 × 14.0 nm bilayers before vertical stitching ($L_z$ = 15.6 nm, bilayer midplanes at 4.30 and 10.70 nm) and clash pruning (0.34 nm protein–lipid, 0.39 nm solute–solvent). Opposing Qa and R N-terminal +6/+7/+8 backbone beads were coupled by identical harmonic springs ($k$ = 1000 kJ $mol^{-1}$ $nm^{-2}$) in GROMACS (reaction-field electrostatics, $r_c$ = 1.1 nm, $\varepsilon_r$ = 15, v-rescale 310 K, semi-isotropic c-rescale 1 bar, 1.0 ns restrained equilibration + 100 ns unrestrained production at 20 fs across $n$ = 3 independent replicates per condition initialized with distinct azimuthal ring rotations [0°, +37°, +73°], independent `insane` lipid packings, and distinct Maxwell–Boltzmann velocity seeds). All cleft observables were referenced to the symmetric 5 Qa–5 R geometric midpoint over 50–100 ns (reported as replicate mean ± SD, $n$ = 3).

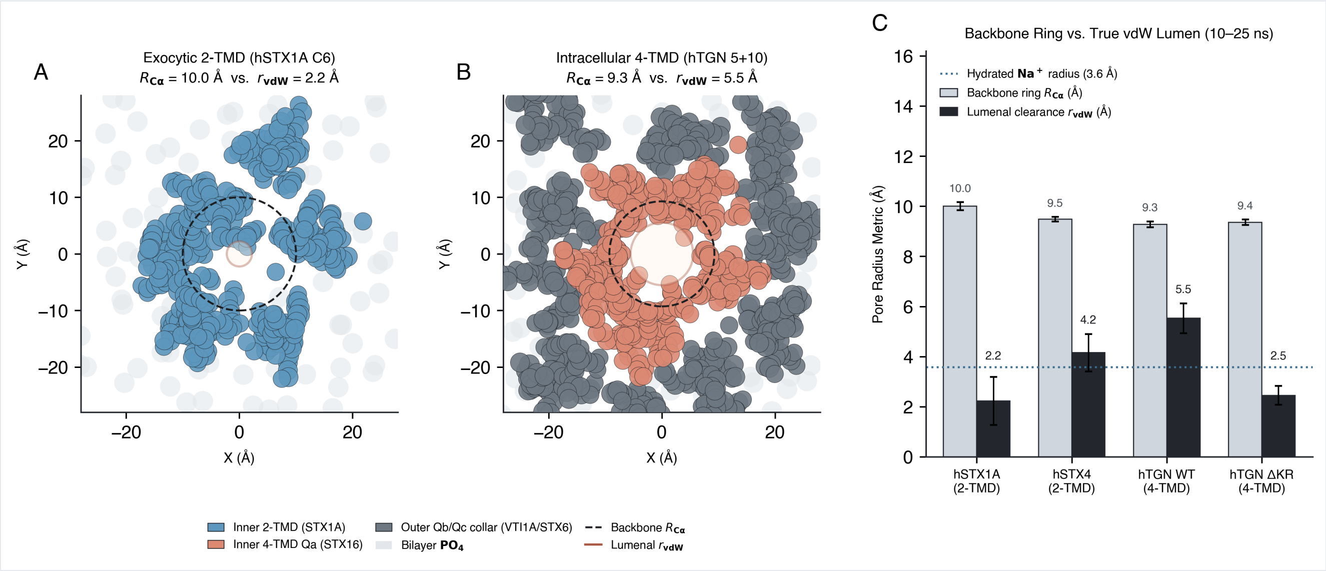


**Fig. S1. Heavy-atom van der Waals lumenal constriction versus Cα-backbone ring radius in equilibrated CHARMM36m + TIP3P all-atom SNARE barrels.** (*A* and *B*) Midplane heavy-atom cross-sections ($|Z| \leq 7$ Å, $t = 25$ ns) of the exocytic 2-TMD hSTX1A C6 barrel (*A*) and the intracellular 4-TMD hTGN 5+10 concentric collar (*B*; inner Qa STX16 in coral, outer Qb/Qc VTI1A/STX6 collar in slate, bilayer $PO_4$ headgroups in light gray). Dashed circles denote the mean inner-ring backbone radius ($R_{C\alpha}$), whereas solid inner rings denote the 6-sector mean heavy-atom van der Waals clearance radius ($r_{vdW}$). (*C*) Equilibrium (10–25 ns mean ± SD) comparison of $R_{C\alpha}$ versus true lumenal $r_{vdW}$ across AA1–AA4 relative to the hydrated $Na^+$ radius (3.6 Å, dotted line), showing how bulky hydrophobic side chains constrict the central core even when the backbone ring remains wide.

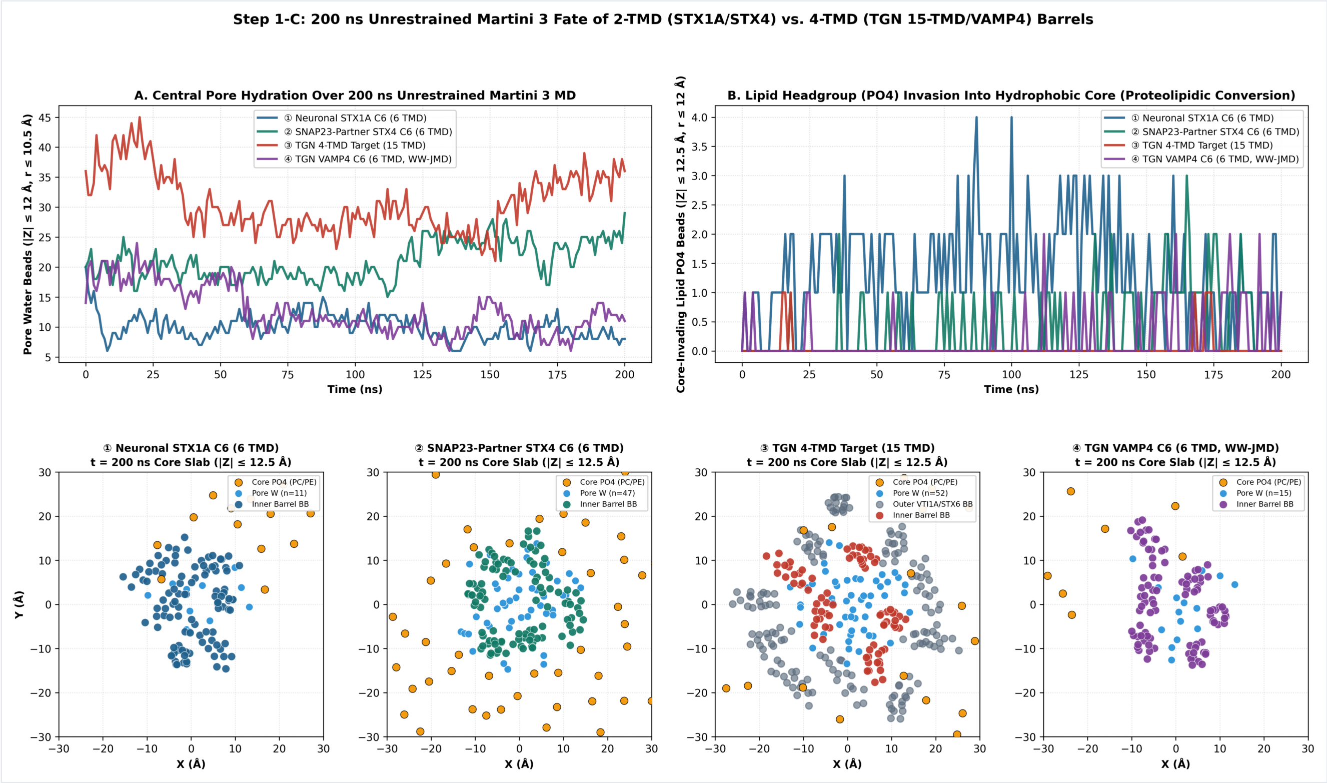


**Fig. S2. Single-bilayer 200-ns Martini 3 coarse-grained 4-way comparison of 2-TMD and 4-TMD SNARE barrels.** 200-ns coarse-grained trajectories comparing hSTX1A C6, hSTX4 C6, hTGN 15-TMD (5 inner STX16 + 10 outer VTI1A/STX6), and VAMP4 C6 in a single POPC bilayer. While Martini 3 accurately captures the outer Qb/Qc steric shield separating bilayer lipids from the inner Qa helices, its 4-to-1 coarse-grained water beads over-wet sub-nanometer hydrophobic pores—an artifact directly resolved by unrestrained CHARMM36m + TIP3P all-atom validation in main-text Fig. 2.

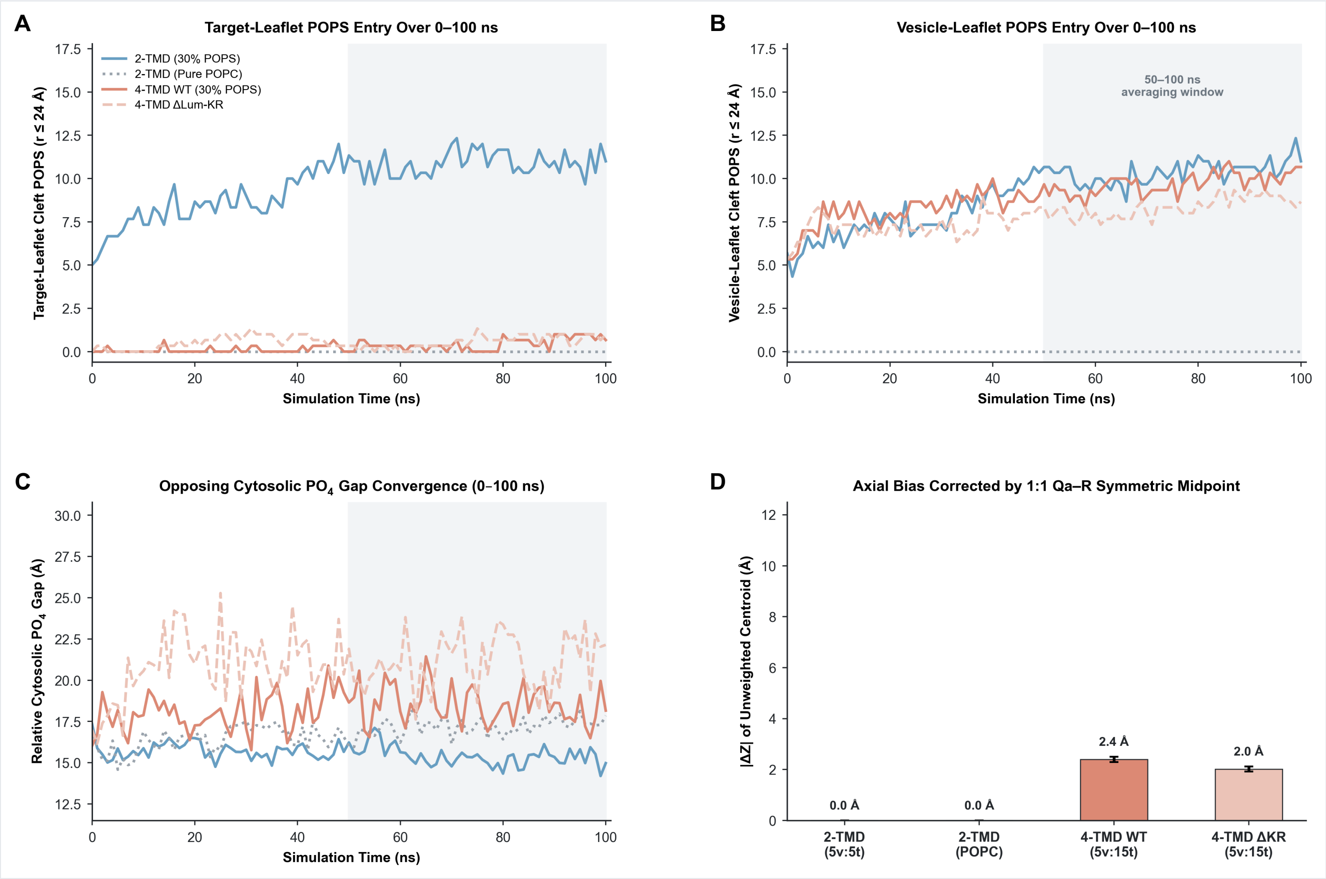


**Fig. S3. Dual-bilayer 100-ns Martini 3 replicate-mean convergence traces ($n = 3$ independent seeds per condition) for *trans*-SNARE C5 junctions (DB1–DB4).** Time evolution over 0–100 ns (shaded equilibrated window 50–100 ns) comparing exocytic 2-TMD rings (DB1, matched anionic PC/PE/PS benchmark; DB2, neutral POPC/POPE control) against intracellular 4-TMD rings (DB3, hTGN WT; DB4, hTGN ΔLum-KR). Panels show cytosolic target-leaflet POPS recruitment (*A*), opposing vesicle-leaflet POPS recruitment (*B*), inter-bilayer cytosolic $PO_4$ cleft gap (*C*), and equilibrated leaflet-asymmetry summary (*D*).

#### Table S1. Evolutionary Summary of SNARE TMD Stoichiometry and Terminal Charge Motifs

| Pathway Class | SNARE Slot | Species (n) | TMD Present | Mean JMD Net (+e) | Mean Luminal K+R | Mean Linker Cys |
|---|---|---|---|---|---|---|
| Exo_Basal_2TMD | Exo_Basal_Qa | 7 | 7/7 | +4.57 | 0.57 | 0.00 |
| Exo_Basal_2TMD | Exo_Basal_Qbc | 8 | 0/8 | +0.00 | 0.00 | 2.38 |
| Exo_Basal_2TMD | Exo_Basal_R | 8 | 8/8 | +4.12 | 0.50 | 0.00 |
| Exo_Neur_2TMD | Exo_Neur_Qa | 5 | 5/5 | +5.60 | 0.60 | 0.00 |
| Exo_Neur_2TMD | Exo_Neur_Qbc | 5 | 0/5 | +0.00 | 0.00 | 3.80 |
| Exo_Neur_2TMD | Exo_Neur_R | 5 | 5/5 | +4.60 | 0.20 | 0.00 |
| TGN_4TMD | TGN_Qa | 7 | 7/7 | +3.14 | 1.00 | 0.00 |
| TGN_4TMD | TGN_Qb | 8 | 8/8 | +2.88 | 1.50 | 0.00 |
| TGN_4TMD | TGN_Qc | 7 | 7/7 | +1.14 | 0.00 | 0.00 |
| TGN_4TMD | TGN_R | 8 | 8/8 | +4.12 | 1.38 | 0.00 |

Source: `Evolutionary_SNARE_TMD_Atlas_8Species_v2.csv` (68 curated ortholog records summarized by functional slot).

#### Table S2. Summary of All-Atom and Coarse-Grained Simulation Systems

| System_Class | System_ID | Resolution_ForceField | Duration_ns | Status | Key_Observable_1 | Key_Observable_2 | Key_Observable_3 |
| --- | --- | --- | --- | --- | --- | --- | --- |
| SingleBilayer_AllAtom | hSTX1A C6 (Neural 2-TMD) | CHARMM36m_TIP3P | 25.0 | DONE_25ns | MidH2O=0.00 | minPO4_r=13.89A | LumSB=0.00 |
| SingleBilayer_AllAtom | hSTX4 C6 (Basal 2-TMD) | CHARMM36m_TIP3P | 25.0 | DONE_25ns | MidH2O=1.94 | minPO4_r=12.89A | LumSB=0.00 |
| SingleBilayer_AllAtom | hTGN 15-TMD (4-TMD WT) | CHARMM36m_TIP3P | 25.0 | DONE_25ns | MidH2O=0.00 | minPO4_r=21.46A | LumSB=3.44 |
| SingleBilayer_AllAtom | hTGN 15-TMD (ΔLum-KR) | CHARMM36m_TIP3P | 25.0 | DONE_25ns | MidH2O=0.00 | minPO4_r=21.44A | LumSB=0.00 |
| DualBilayer_CG | 2-TMD (30% POPS) | Martini3_GROMACS | 100.0 | DONE_100ns | TgtPOPS=10.90±1.79 | VesPOPS=10.37±2.01 | RelGap=15.41±0.34A |
| DualBilayer_CG | 2-TMD (Pure POPC) | Martini3_GROMACS | 100.0 | DONE_100ns | TgtPOPS=0.00±0.00 | VesPOPS=0.00±0.00 | RelGap=17.19±0.69A |
| DualBilayer_CG | 4-TMD WT (30% POPS) | Martini3_GROMACS | 100.0 | DONE_100ns | TgtPOPS=0.44±0.75 | VesPOPS=9.72±2.61 | RelGap=18.53±1.43A |
| DualBilayer_CG | 4-TMD ΔLum-KR | Martini3_GROMACS | 100.0 | DONE_100ns | TgtPOPS=0.56±0.39 | VesPOPS=8.33±2.00 | RelGap=21.12±1.88A |

Source: `TableS2_Simulation_Systems_Summary.csv`.
